# Pleiotropy and compensation under adaptive conflict: a quantitative-genetic model

**DOI:** 10.64898/2026.12.01.770638

**Authors:** Léonard Dekens, James DiFrisco

**Affiliations:** Francis Crick Institute, London UK

**Keywords:** pleiotropy, epistasis, modularity, polygenic adaptation, infinitesimal model, asymptotic analysis, co-option, serial homology, developmental system drift

## Abstract

A central problem in evolutionary biology is understanding how organisms adapt to novel selection pressures without losing the adaptations they already possess. This problem is sharpened by pervasive pleiotropy (the propensity of genes to influence multiple traits at once) and epistasis (non-additive interactions between genes). Existing work suggests that conflicting selection pressures on pleiotropically linked traits are adaptively resolved through changes at modifier loci that reduce pleiotropy. We propose that adaptive resolution can also occur through compensatory changes in the small-effect polygenic background of already adapted traits, without reducing pleiotropy. We develop an integro-differential equation model to analytically investigate the conditions under which either mode—pleiotropy reduction versus polygenic compensation—contributes more to the resolution of adaptive conflict. This requires coupling the transmission of large-effect Mendelian loci and a small-effect infinitesimal background in the same dynamical model. In an asymptotic regime of small mutational variance, we derive a limit system of highly reduced complexity that retains the fundamental dynamics of the genetic components. On this basis, we find that the balance between pleiotropy reduction and polygenic compensation depends on the relative selection strengths on the pleiotropically linked traits as well as on the magnitude and sign of epistasis between genetic components. These results provide a framework for explaining how pleiotropic conflict arising from gene co-option or from divergence of serial homologues is resolved, and why the genetic underpinnings of conserved traits often diverge between species.

## 1 Introduction

A key challenge in evolution is understanding how populations adapt to novel selection pressures without undermining the adaptations they already possess (Orr 2000; Welch and Waxman 2003; Otto 2004). A leading hypothesis to explain this capacity is that organisms possess a modular genotype-phenotype map (Wagner and Altenberg 1996; Wagner, Pavlicev, and Cheverud 2007). Modularity, understood as restricted pleiotropy across functionally distinct traits (Wagner and Zhang 2011), allows a given trait to respond to selection without this response changing other traits that may be already well-adapted. However, selection can act in circumstances where traits do not have a modular genetic architecture. This is especially the case when selection targets new structures built by co-option of existing genes from other contexts. Co-option—an established mechanism for the evolution of new structures and functions (True and Carroll 2002; Davidson 2010)— creates pleiotropic links across novel and ancestral traits that may be subject to conflicting selection pressures. Similarly, serial homologues share pleiotropic genes, leading to conflict when selection favors their adaptive divergence. There is therefore a need to understand how evolving populations respond to conflicting selection pressures on non-modular, pleiotropically linked traits.

Three premises jointly entail that natural populations will commonly face such conflicts. (1) Populations respond to directional selection with genetic changes in that direction; (2) many genes are pleiotropic (Zhang 2023); and (3) many traits are subject to stabilizing selection (Lande 1976; Johnson and Barton 2005; Estes et al. 2007; Hodgins-Davis, Rice, and Townsend 2015). A directional response to selection will therefore tend to perturb already-adapted traits, producing conflicts that must be adaptively resolved.

Conflicting selection pressures like the above have been analyzed in a class of approaches known as “corridor models” (Wagner 1984; Bürger 1986; Wagner 1988; Baatz and Wagner 1997; Pavlicev, Cheverud, and Wagner 2011; Melo and Marroig 2015). Previous studies have suggested that population variation at modifier loci (or “relationship QTLs” (Pavlicev et al. 2007)) for pleiotropic genes allows pleiotropy to be tuned down in response to conflicting selection on the pleiotropically associated traits (Pavlicev and Wagner 2012; Guillaume and Otto 2012; Watson et al. 2014; Melo and Marroig 2015; Petit and Rouzic 2023). We suggest that another type of response to selection is worth consideration. If the trait under stabilizing selection is polygenic, then pleiotropy can be maintained as long as its deleterious effects are compensated by polygenic adaptation (Pritchard and Di Rienzo 2010; Pritchard, Pickrell, and Coop 2010, Barghi, Hermisson, and Schlötterer 2020). In this mode, the conflict may be resolved without reducing pleiotropy or increasing modularity. These two responses to selection—pleiotropy reduction and polygenic compensation—have different consequences for the rate of adaptation, for the expected amount of genetic divergence underlying conserved traits, and for how serial homologues specialize.

The aim of this study is to systematically investigate the conditions that determine whether pleiotropy reduction or polygenic compensation contributes more to resolving adaptive conflicts due to pleiotropy. To do so, we focus on a genetic architecture reflecting co-option and serial homology. We model the evolutionary dynamics of the genotype distribution of a population via an integro-differential equation. This equation features a new operator that combines the joint inheritance of multiple genetic components across generations: two continuum-of-alleles loci accumulating mutations (Kimura 1965; Burger 2000) alongside a highly polygenic background inherited according to the infinitesimal model (Fisher 1919; Barton, Etheridge, and Veber 2017). One of the loci is a modifier of pleiotropy, represented in line with previous models of modifier evolution (Feldman 1972; Charlesworth 1993; Otto and Barton 1997; Guillaume and Otto 2012; Proulx and Teotónio 2022). Together these form the genetic basis of two traits under conflicting selection. We also include epistatic interactions between genetic components that render the genotype-phenotype map non-linear (Hansen 2013; Carter, Hermisson, and Hansen 2005). Using this model, we examine how the relative contributions to adaptation from pleiotropy reduction versus polygenic compensation vary with the strengths of selection and with the strength and sign of epistasis. Working in the regime where adaptation requires many small mutational steps, we heuristically derive a limit model with highly reduced (analytical and numerical) complexity compared to the full integro-differential equation without relying on any a priori Gaussian assumptions about the trait distribution or the allelic distributions, extending the tools introduced in Diekmann et al. 2005; Perthame and Barles 2008; Barles, Mirrahimi, and Perthame 2009; Calvez, Garnier, and Patout 2019; Patout 2023; Dekens, Otto, and Calvez 2022; Dekens and Mirrahimi 2022; Garnier et al. 2023).

Analytical and numerical results show that the response to divergent selection pressures on pleiotropically correlated traits is not necessarily driven by decrease in pleiotropy, although in much of the parameter range there is, on average, a decrease in pleiotropy. We find that, all else being equal, the balance between pleiotropy reduction and polygenic compensation depends on two features of the model: the relative strengths of directional versus stabilizing selection and the epistatic links. When directional selection is stronger, pleiotropy is reduced more, whereas when stabilizing selection is stronger, there is more polygenic compensation. This balance is modulated by epistasis between the pleiotropic locus and polygenic background, such that pleiotropy reduction dominates only if epistasis is positive. We also find that the sign and strength of epistasis introduce non-trivial and non-monotonic adaptive dynamics: epistasis can favor the decrease, maintenance, or even *increase* of pleiotropy. Certain conditions of epistasis can flip the adaptive conflict into an adaptive synergy. We discuss how these results inform our understanding of the resolution of pleiotropic conflict after co-option, the divergence of serial homologues, and the genetic architecture of adaptive developmental system drift.

## 2 Methods

### 2.1 Model

The model describes two traits that are pleiotropically linked, where one trait is under directional selection and the other is under stabilizing selection, and where there are two possibilities for resolving the adaptive conflict: pleiotropy reduction or polygenic compensation in the stabilized trait. There are many possible genetic architectures that can realize this scenario and that cannot all be represented in detail in the same model. We choose a genetic architecture in which the directionally selected trait ***Z***_**1**_ is determined by a single locus ***x***_**1**_ ∈ ℝ and the stabilized trait ***Z***_**2**_ is determined by that same locus as well as an infinitesimal background ***x***_**2**_ ∈ ℝ (see Fig. 1). The pleiotropic effect of the locus ***x***_**1**_ on the stabilized trait is modulated by a modifier locus ***α*** ∈ ℝ. The asymmetric architecture of the two traits is chosen to reflect the biology of co-option and serial homology as well as to force pleiotropic interference, the resolution of which is the focus of this study. We exclude non-pleiotropic genes for ***Z***_**1**_, which would contribute to adaptation of ***Z***_**1**_ but not to pleiotropic conflict, and would likely not alter the relative balance of pleiotropy reduction and polygenic compensation.

**Figure 1:**
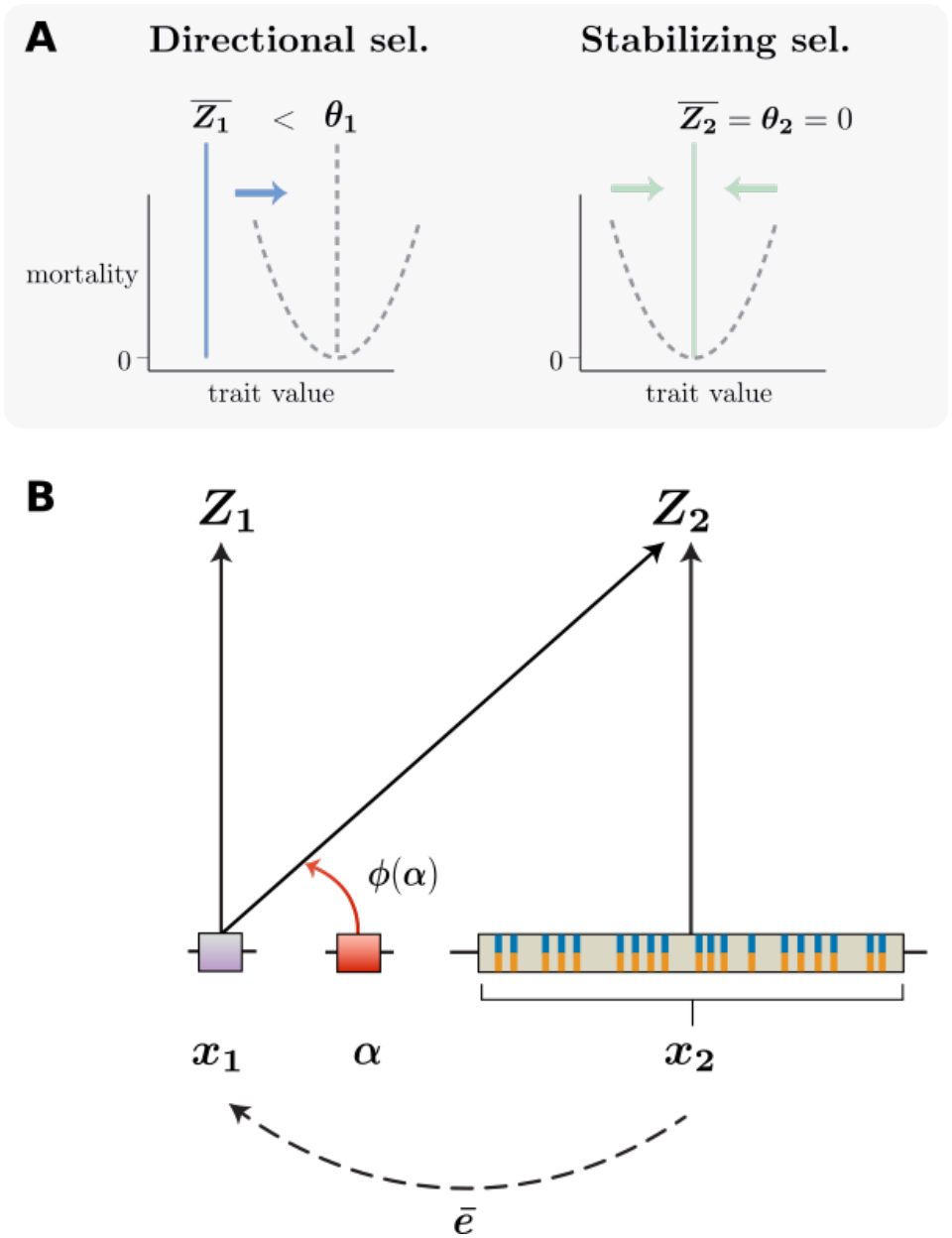
A schematic illustration of the modeled genotype-phenotype map. A. Trait ***Z***_**1**_ is under directional selection and trait ***Z***_**2**_ is under stabilizing selection. **B. *x***_**1**_ is a pleiotropic locus influencing ***Z***_**1**_ and ***Z***_**2**_, ***α*** is a one-locus modifier of the effect of ***x***_**1**_ on ***Z***_**2**_ via the function ***ϕ***(***α***), ***x***_**2**_ is the polygenic background of ***Z***_**2**_, and ***ē*** is the average epistatic effect of ***x***_**2**_ on the contribution of ***x***_**1**_ to ***Z***_**1**_. In the context of co-option, ***x***_**1**_ represents a co-opted gene and ***Z***_**1**_ is the novel trait under directional selection. ***x***_**2**_ is the polygenic background of the original trait ***Z***_**2**_, in which ***x***_**1**_ is also expressed. In the context of serial homology, ***Z***_**2**_ represents the stabilized aspect of the serial homologues (e.g., molar or limb morphology), and ***Z***_**1**_ represents the changing aspect of the diverging homologue. In both contexts, adaptive conflict induced by change in ***x***_**1**_ can be resolved by modifying pleiotropy ***α*** or by polygenic compensation in ***x***_**2**_. See Discussion for details.

#### Genotype-phenotype map

Let us specify how the genetic components introduced above determine the two traits under selection. The genotype-phenotype map for ***Z***_**2**_ is as follows:

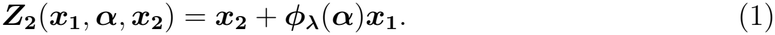

The pleiotropy modifier ***α*** tunes the effect of ***x***_**1**_ on ***Z***_**2**_ via the sigmoid function 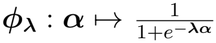 with values in (0, 1). The fixed parameter ***λ*** *>* 0 sets the slope of ***ϕ***_***λ***_ at ***α*** = 0 (specifically, ***λ*** = 4***ϕ***_***λ***_^*′*^(0)). In other words, ***α*** can take any value in ℝ and ***ϕ***_***λ***_ maps it to a unique value between 0 and 1 (exclusive), which represents how much ***x***_**1**_ affects ***Z***_**2**_. The value of ***ϕ***_***λ***_(***α***) represents the degree of pleiotropy in the genotype–phenotype map, from minimal pleiotropy for values close to 0 to maximal pleiotropy for values close to 1.

The genotype-phenotype map for ***Z***_**1**_ is:

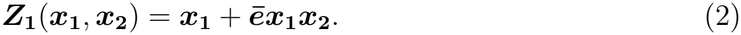

We incorporate epistasis by assuming that the effect of ***x***_**1**_ on ***Z***_**1**_ depends on the genetic background in ***x***_**2**_. This assumption is based on the observation that genes co-opted into a new context often bring along interaction partners from the ancestral context. Because it would be analytically intractable to describe the many epistatic interactions between all loci in ***x***_**2**_ and the locus ***x***_**1**_ in all generality, we assume that the total epistatic interaction is bilinear in ***x***_**1**_ and ***x***_**2**_ with a mean epistatic coefficient ***ē*** ∈ ℝ, which reads: ***ēx***_**1**_***x***_**2**_. This approximation is based on the multilinear epistasis framework introduced in Hansen and Wagner (2001), which suggests that the sum of all epistatic interactions between the many small-effect genes in ***x***_**2**_ and the gene underlying ***x***_**1**_ is proportional to the product of ***x***_**1**_ and the sum of these many small-effect genes (***x***_**2**_). Without epistasis (***ē*** = 0), the trait value for ***Z***_**1**_ is simply determined by ***x***_**1**_. ***Z***_**1**_ and ***Z***_**2**_ are assumed to not be influenced by environmental factors.

To study how this genotype–phenotype map evolves under selection, we use a population-dynamic model.

#### Population dynamics

The model considers a panmictic population of sexually reproducing haploid individuals. Each individual is characterized by the two quantitative traits ***Z***_**1**_(***x***_**1**_, ***x***_**2**_) ∈ ℝ and ***Z***_**2**_(***x***_**1**_, ***α, x***_**2**_) ∈ ℝ introduced above, where the genotype (***x***_**1**_, ***α, x***_**2**_) ∈ ℝ^3^ determines these traits according to (2) and (1). The distribution of the genotype within the population is denoted by ***n***. The individuals reproduce at a rate ***r*** *>* 0, and they die from natural selection as encoded by the sum of the trait-dependent selection functions ***s***_**1**_ ≥ 0 (on ***Z***_**1**_) and ***s***_**2**_ ≥ 0 (on ***Z***_**2**_). They also die from uniform density regulation with intensity ***γ*** *>* 0 at a rate proportional to the population size 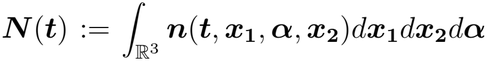, where ***t*** ≥ 0 denotes time. The population is assumed to be large enough that the stochastic effects of genetic drift and demographic fluctuations can be neglected. Following classical quantitative genetic models (Walsh and Lynch 2018), we describe the temporal dynamics of the genotypic distribution within the population ***n*** through the following dynamical equation (for (***t, x***_**1**_, ***α, x***_**2**_) ∈ ℝ_+_ × ℝ^3^)

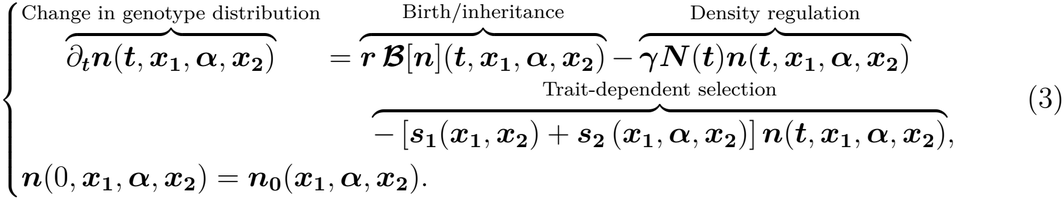

The initial distribution ***n***_**0**_ is assumed to have positive mass 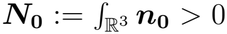 and to be unimodal centered on (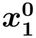, ***α***^**0**^, 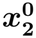) ∈ ℝ^3^ and with exponentially decreasing tails.

We next describe the main additional features of this model: the shape of the selection functions (***s***_**1**_ and ***s***_**2**_) and the inheritance of each genetic component.

#### Selection functions

We assume that both ***Z***_**1**_ and ***Z***_**2**_ are under quadratic selection functions ***s***_**1**_ ≥ 0 and ***s***_**2**_ ≥ 0. Directional selection on ***Z***_**1**_ is modeled as quadratic selection in which the initial trait mean is displaced from the optimum ***θ***_**1**_. Stabilizing selection on ***Z***_**2**_ is modeled as quadratic selection in which the initial trait mean is already at the optimum ***θ***_**2**_. In other words, we assume that 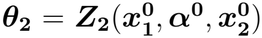 and 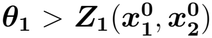. Strengths of selection on the two traits are defined by the following parameters 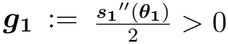 and 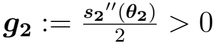, such that:

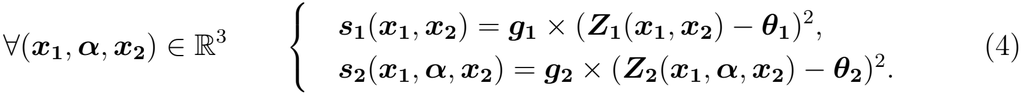

***s***_**1**_ and ***s***_**2**_ represent trait-dependent mortality rates (selective loads), increasing with squared distance from the optima, and are thus negatively related to fitness. The model is invariant to translation in the trait space, so we set ***θ***_**2**_ = 0 without loss of generality.

#### Inheritance of the genotype

The (unlinked) components of the genotype (***x***_**1**_, ***α, x***_**2**_) are inherited as follows.

We assume that a continuum-of-alleles segregates at the single locus ***x***_**1**_ (following Kimura 1965; Burger 2000). The inheritance of this gene is Mendelian and mutations accumulate according to the following rule. The difference due to mutations between an offspring’s allele and the one it inherited from its parents follows a centered Gaussian distribution with mutational variance 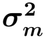. Mathematically, this means that, if we denote 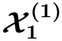 and 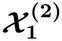 as the random variables of the parental alleles, then their offspring’s allelic value ***X***_**1**_ is:

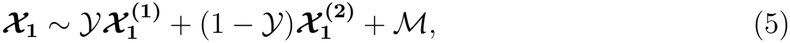

where *Y* and *ℳ* are two independent random variables. *Y* follows a Bernoulli distribution with parameter 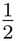, representing unbiased Mendelian inheritance. *ℳ* follows a Gaussian distribution with mean 0 and variance 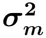, representing random draws of the mutational effect (see Kimura 1965; Burger 2000).

We assume that a continuum-of-alleles also segregates at the modifier locus ***α***, which is inherited and accumulates mutations in the same way as ***x***_**1**_.

Finally, the polygenic background ***x***_**2**_ ∈ ℝ influencing ***Z***_**2**_ represents the summary contribution of many additive small-effect genes that recombine freely. Therefore, we assume that this component is inherited according to the infinitesimal model (Fisher 1919; Barton, Etheridge, and Veber 2017). The value of an offspring’s infinitesimal background is drawn from a Gaussian distribution centered on the mean between the two parental values of ***x***_**2**_ and with segregational variance ***σ***^2^. This segregational variance (also called within-family variance) represents the aggregate stochasticity of the Mendelian inheritance of the many genes in ***x***_**2**_. Mathematically, this means that, if 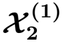 and 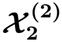 are the random variables of the parents’ infinitesimal background and ***X***_**2**_ is the random variable of their offspring’s, then:

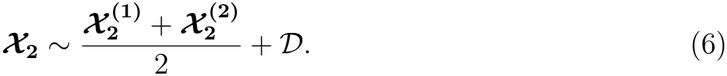

The segregational deviation *D* represents within-family variation due to Mendelian segregation at the many loci of ***x***_**2**_. It is assumed to be independent of the parental random variables and follows a normal distribution of mean 0 and of variance ***σ***^2^.

The joint inheritance of the three genetic components is the combination of the three inheritance processes detailed above, which are encoded into the reproduction operator ℬ. The full expression of the latter is detailed in Appendix A. Independent inheritance does not necessarily imply linkage equilibrium, since selection generates associations between the components. These associations are retained in the full model (3) and analyzed in Proposition B.1, which shows that they vanish at leading order in the regime of small mutational variance.

### 2.2 A limit model in the regime of small mutational variance

The model (3) is strongly non-local, non-linear, and high-dimensional, in large part due to the reproduction operator (detailed in Appendix A). A fully general analysis would be therefore extremely complex and its numerical resolution would be computationally costly. We therefore focus our analysis on the situation where the variance of mutations is small, meaning that the adaptive approach of *Z*_1_ towards its new optimum *θ*_1_ requires many mutational steps. In this regime of small variance, we heuristically derive a simplified limit model from (3) that captures the fundamental dynamics of the genotypic distribution.

#### Rescaling in the regime of small mutational variance

In the regime where the mutational variance 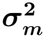 is small relative to the variance of selection on ***Z***_**1**_ (which is 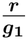), we expect the genotype distribution in the population to be narrowly concentrated at each time. The limit system captures the dynamics of this distribution by tracking the mean of each genetic component (***x***_**1**_, ***α, x***_**2**_) and the changing variance of the two allelic distributions at the loci ***x***_**1**_ and ***α*** (the distribution of ***x***_**2**_ is shown to asymptotically have a constant variance, see Proposition B.1). To make the shift of regime explicit, we introduce the small parameter 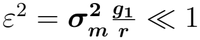 to represent the rescaled mutational variance. Next, we rescale the parameters of the model (3) in order to place ourselves in the timescale of evolutionary changes due to mutations. This reduces the dimensionality of the parameter space:

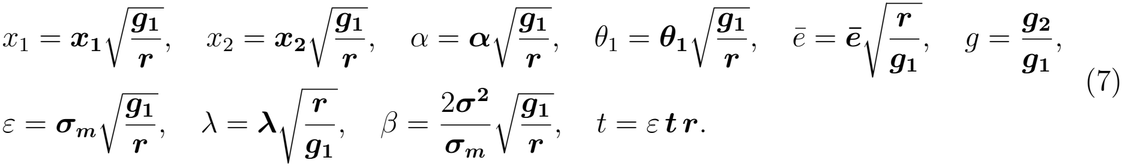

Old variables are written in bold and new variables without bold. Note that the genetic components are all rescaled according to the standard deviation of the directional selection on 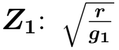 . Additionally, the ratio between the two strengths of selection ***g***_**1**_ and ***g***_**2**_ is summarized in a new variable 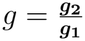. The latter and the rescaled epistasis coefficient *ē* will be the two focal parameters in our results. We similarly rescale the genotype distribution by the carrying capacity 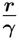, so that population size is represented in units of carrying capacity:

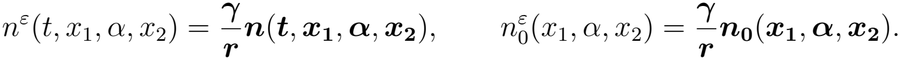

thus eliminating ***γ*** (death rate by density regulation) and ***r*** (reproduction rate) by rescaling. The rescaled reproduction operator ℬ^*ε*^ is detailed in Eq. (19) (in Appendix A) and involves *ε* and the new parameter *β*. The latter represents how the segregational variance ***σ***^**2**^ is rescaled with regard to the mutational variance 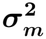 . *β* is assumed to be of order 1 so that the variances contributed by mutation and segregation at the population level have the same order of magnitude *ε* after rescaling (henceforth, we set *β* = 1, see Appendix A for details). This ensures that non-trivial dynamics of adaptation can arise from both the single loci and *x*_2_, rather than being driven by one component simply because its contribution to population variance is much greater. The dynamics of the genotype distribution (3) with the new variables and parameters becomes (for (*t, x*_1_, *α, x*_2_) ∈ ℝ_+_ × ℝ^3^):

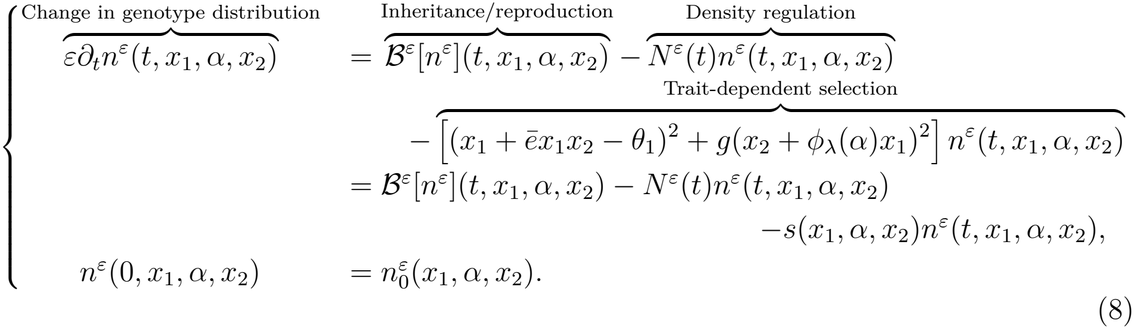

Note that the timescale in (8) is rescaled to match the amount of trait variance introduced within the population per unit time (of order *ε*). This is to ensure the model captures the evolutionary changes at an appropriate resolution.

#### Approximation of the genotypic distribution *n*^*ε*^ in the regime of small variance

We derive heuristics for the asymptotic impact of mutation and segregation on the genotypic density *n*^*ε*^, yielding an approximation of its multivariate shape when *ε* ≪ 1 (see Appendix B). At leading order, the joint distribution *n*^*ε*^(*x*_1_, *α, x*_2_) is close to the product of its marginal distributions, so that the genetic components are at linkage equilibrium (see Proposition B.1):

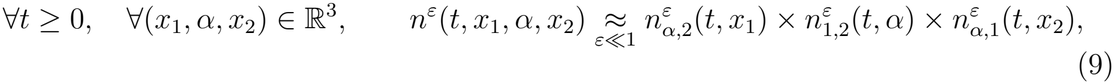

which involves the marginal distributions:

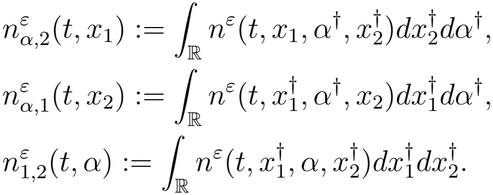

Despite this remarkable separation of variables, this is not enough to directly simplify (8) by integration, because the dynamics of the genetic components are entangled by selection. Nevertheless, the asymptotic analysis of the influence of the reproduction operator shows a crucial difference between the shapes of the marginal distributions 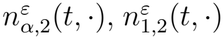 and 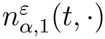.

For the marginal distribution 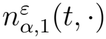 of the infinitesimal component *x*_2_, asymptotic analysis shows this is well approximated by an explicit Gaussian distribution with a fixed variance *ε* and a changeable mean 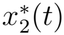. As a result, the mean of *x*_2_ changes with adaptation but the variance does not (in line with Patout 2023).

This differs from the marginal distributions of variables mainly influenced by mutation-selection balance 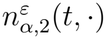 and 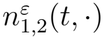. Their shapes are defined implicitly as solutions of differential equations, and thus they change with the dynamics of adaptation. Even under the assumptions of monomorphism, it is not possible (to our knowledge) to obtain a closed system on the limit mean allelic values 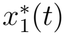, *α*^*\**^(*t*), and the limit variances at the order of *ε* : *εV*_1_(*t*), *εV*_*α*_(*t*). This means that it is necessary to solve the differential equations on the whole shapes to then extract their features (mean, variance, skew, etc.). However, because in this regime of small variance the distributions are expected to be concentrated and peaked at all times (Diekmann et al. 2005), the analysis of the shapes has to be done on a different level from 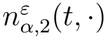 and 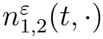—i.e., on their rescaled log transforms 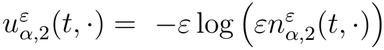 and 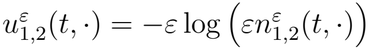 (also known in the literature as Hopf-Cole transforms). Tracking these proxies of the genotypic distribution rather than the distribution itself asymptotically yields a smooth function whose minimum locates the mean and whose curvature sets the variance (see Appendix B).

#### Limit system

Our formal asymptotic analysis yields a limit system composed of three ODEs describing the joint temporal dynamics of the limit mean genetic components (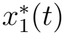, *α*^*\**^(*t*), 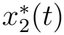), one algebraic equation describing the instantaneous population size *N*^*\**^(*t*) given the mean genetic components, and two PDEs that describe the temporal dynamics of the whole shapes of the marginal distributions’ proxies *u*^*α*,2^ and *u*^1,2^ (for the formal limits of 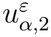 and 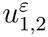, see Appendix C). We derive this limit system in Appendix C under the assumption that *u*^*α*,2^(*t*, ·) and *u*_1,2_(*t*, · ) are strictly convex around their minima and globally monotonous elsewhere (in agreement with numerical solutions of (8)—see Appendix C). The two PDEs are first-order PDEs called Hamilton-Jacobi (HJ) equations and must be solved simultaneously with the ODEs in order to compute the rescaled variances of the marginal distributions *V*_1_(*t*) and *V*_*α*_(*t*) involved in the ODEs. These variances are the inverse of the curvatures of the solutions of the HJ equations at their minimal points 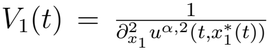 and 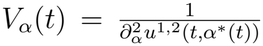 (expressions that are well-defined due to the strict convexity assumption).

The limit system reads (for *t* ∈ ℝ_+_):

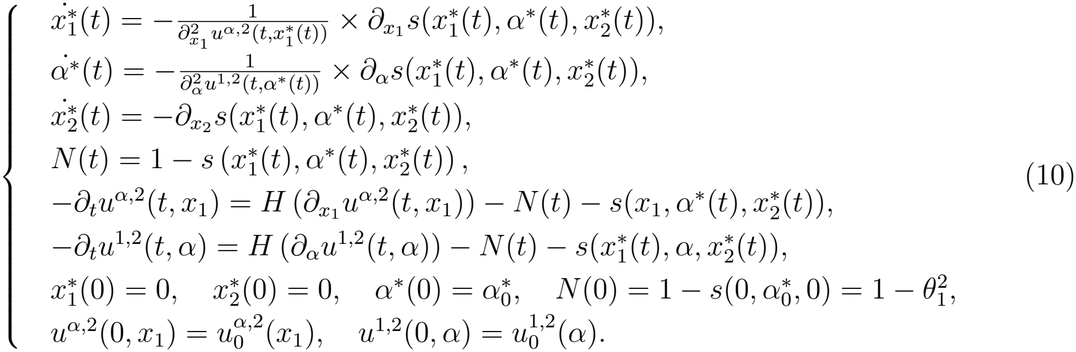

where *s* denotes the total selection function: *s*(*x*_1_, *α, x*_2_) = (*x*_1_ + *ēx*_1_*x*_2_ − *θ*_1_)^2^ + *g*(*x*_2_ + *ϕ*_*λ*_(*α*)*x*_1_)^2^ and the function 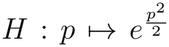 denotes the Laplace transform of the rescaled Gaussian mutation kernel 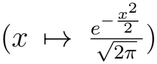. We assume that the initial functions 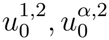 respect the strict convexity assumption H (see Appendix C).

The two PDEs of the limit system (10) govern the dynamics of the *x*_1_ and *α* marginal distributions through their proxies *u*^*α*,2^ and *u*^1,2^, whose minima locate the mean components 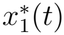, *α*^*\**^(*t*) and whose curvatures at those minima supply the variances *V*_1_(*t*), *V*_*α*_(*t*) entering the ODEs. The ODEs indicate that each limit mean genetic component 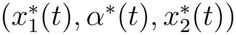 evolves under selection *s* toward higher fitness and that the rate of change is proportional to the rescaled population variance of these genetic components 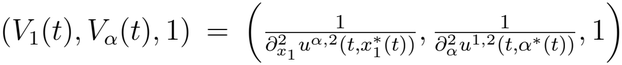. The resulting response of each mean follows the classical form of the response to selection (variance times selection gradient; see Lande 1976; Walsh and Lynch 2018). However, whereas standard quantitative-genetic treatments typically impose a fixed genetic variance, here the variances *V*_1_ and *V*_*α*_ emerge from mutation–selection balance on the whole genotypic distribution (without assuming *ad hoc* closure of moments).

This feature of the model is essential to the result that the contribution of *ϕ*(*α*) versus *x*_2_ to the adaptive response depends on the ratio *g* between stabilizing and directional selection. Because selection depletes variance at a locus, *V*_*α*_ declines as *g* increases, in agreement with simulations and asymptotic steady state analysis (61). By contrast, selection does not deplete variance in *x*_2_ according to the infinitesimal model. Simulations also show *V*_*α*_ traversing a large range of values over the time-course (see e.g. Fig. 13e). Imposing a fixed variance thus erases the dependence on *g* (as seen in Fig. 12) and necessarily either overestimates or underestimates the evolving variance.

## 3 Results

In this section, we denote 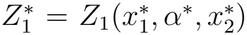 and 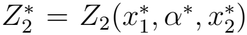, where the means (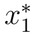, *α*^*\**^, 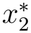) are given by solutions of (10) and the gene-to-traits functions are defined in (1) and (2).

### 3.1 Analytical results

#### Initial adaptive change

Let us first detail the gradient of the selective load ∇*s*, as it will be the basis of the results that follow.

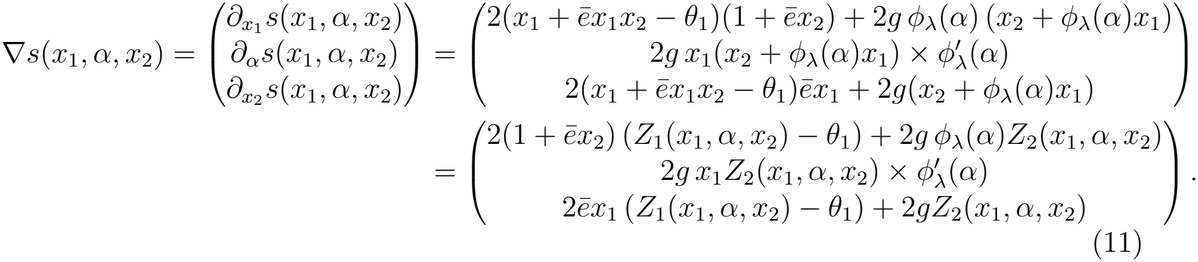

The above, together with the initial conditions laid out in (10), produce the following first-order adaptive change:

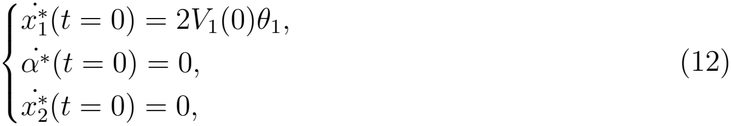

where we denote 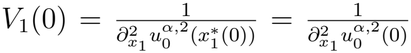 as the initial variance in the direction of *x*_1_. (12) indicates that, at the first order, the initial adaptive change lies solely in 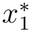, which responds to the directional selection provoked by the initial displacement of the optimum *θ*_1_, at a rate proportional to the initial variance in this component *V*_1_(0) and *θ*_1_. The two other components do not initially change at the first order, because 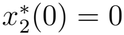 is at its optimum and *α*^*\**^(0) only impacts ∇*s* through the product 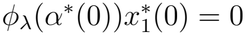.

Changes in *α*^*\**^ and 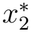 quantify how much the population responds to pleiotropic conflict with pleiotropy reduction and polygenic compensation, respectively. To understand more finely how these two quantities behave initially, we compute the initial change at the next order:

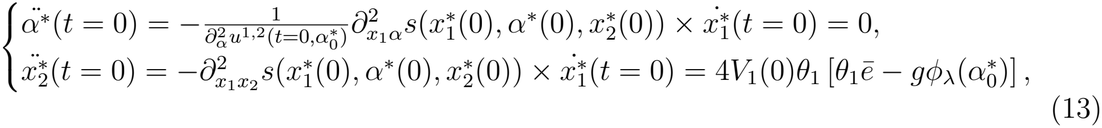

relying on (10), (11) and (12). A first result is thus that there is a chronological order to the initial response to selection. According to (12), 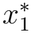 changes first due to the initial displacement of *θ*_1_, perturbing 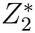 away from *θ*_2_ by pleiotropy. Unless there is a perfect balance between the second-order forces acting on 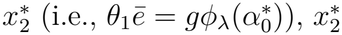 responds to the initial displacement at second order whereas *α*^*\**^ only responds at a later order. (11) shows that there is a linear influence of 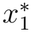 on the gradient of selection on 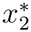, whereas the influence of 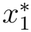 on the gradient of selection on *α*^*\**^ is genuinely nonlinear. Therefore, *α*^*\**^ is generally initially the slowest of the three genetic components to change.

The bracketed term in (13) indicates how the first-order motion in 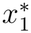 influences the direction and magnitude of the second-order change in 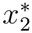 by means of the balance 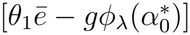. Starting in the condition without epistasis between 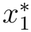 and 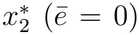, the bracket reduces to 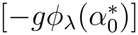, and therefore 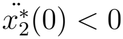. In response to the pleiotropic change in 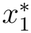, then, stabilizing selection on 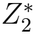favors a compensatory decrease in *x*_2_. The strength of this response is proportional to *g* (the ratio of stabilizing to directional selection) and the degree of initial pleiotropy 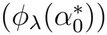.

Contrary to intuition, however, 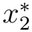 does not necessarily decrease to bring 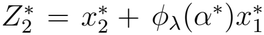 closer to its optimum, but can increase in certain conditions. When epistasis is negative *ē <* 0, decrease in 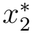 aligns with its epistatic contribution to adaptation of 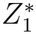, leading to accelerated polygenic compensation. Conversely, if epistasis is positive *ē >* 0, the contributions of 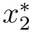 to 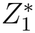and to 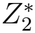are in conflict: a decrease in 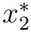is favored to bring 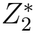back to its optimum, while an *increase* in 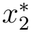 is favored to increase 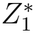 further via epistasis. If epistasis is above the threshold 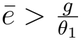, the influence of 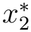 on 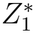 via epistasis with 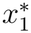 initially matters more for improving individual fitness than compensating for the pleiotropic displacement of 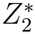. Under this condition there is an initial increase in 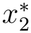 to support the increase in 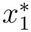 and thus of 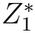, irrespective of the initial pleiotropy level 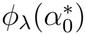. If epistasis is positive but below that threshold 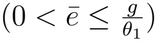, then the initial level of pleiotropy determines whether it is favorable to increase 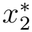 to support 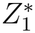’s increase (for weak pleiotropy 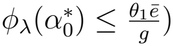 or to decrease 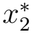 to bring 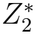 back to its optimum (for strong pleiotropy 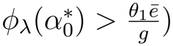.

#### Limit manifold for the genetic components

Beyond the initial change described above, the stationary values of the mean genetic components of (10) are given by the solutions to the following system:

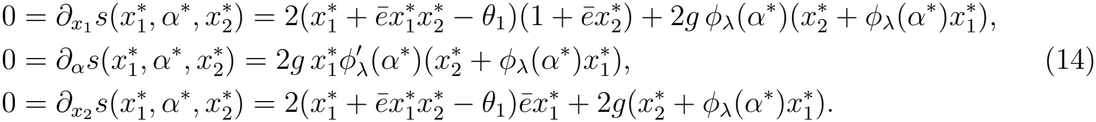

We henceforth denote *ϕ*^*\**^ := *ϕ*_*λ*_(*α*^*\**^) ∈ (0, 1), recalling that *ϕ*_*λ*_ is a bijection from ℝ to (0, 1). As soon as *θ*_1_ ≠ 0, one can show algebraically that 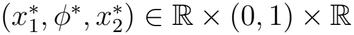 are solutions of (14) if and only if the two traits involved are at their optima:

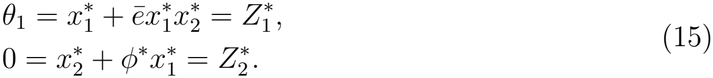

We show that the set of solutions 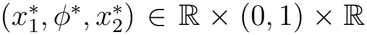 of (15) is a 1d manifold for which 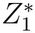 and 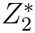 are at their optima (see Appendix D). A 1d manifold of stationary states results from the fact that the system comprises two constraints and three degrees of freedom. Given that every point on the manifold is a possible stationary state, which point is reached depends on initial conditions and parameter values. Determining the balance of changes in *ϕ*^*\**^ and 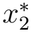 thus requires numerical solutions for specific trajectories.

The analytical description of the limit manifold does bring some qualitative information. Under strong positive epistasis 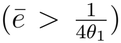, the asymptotic value of the modifier of pleiotropy *ϕ*^*\**^ is uniformly bounded by 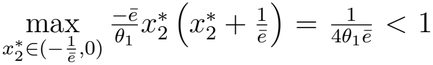. This indicates that pleiotropy has an asymptotic upper bound below 1 when the product *θ*_1_*ē* is greater than 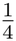.

In addition, with positive epistasis *ē >* 0, the admissible part of the limit manifold given by (55) and (56) is restricted to a half-plane 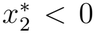. However, as shown earlier, with positive epistasis, 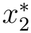 initially increases from 0 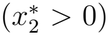, either with strong epistasis 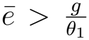 and any initial pleiotropy, or with mild positive epistasis 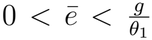 and weak initial pleiotropy 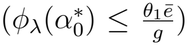. In these cases, since the trajectory of 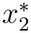 is continuous, it is necessarily non-monotonic. This is due to the initial increase of 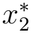 to support fast adaptation of 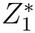, to the detriment of 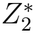. Once 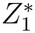 is close to its optimum, there is a second compensatory phase of bringing *Z*_2_ back to its optimum.

### 3.2 Numerical results

One of the main advantages of deriving the limit system (10) is that its numerical solutions are much less computationally costly than they are for the full model (8). While (10) is composed of 3 ODEs and 2 PDEs instead of just one PDE for (8), the dimensions of the objects involved in (10) are much smaller than in (8). This is because the PDEs involved in the limit model (10) are defined on uni-dimensional spaces, whereas the PDE involved in the full model (8) is defined on a 3-dimensional space.

To simulate the limit system, we set the initial mean genetic components to 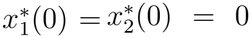, and consider three different initial values for the modifier of pleiotropy 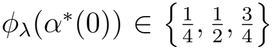. We choose to set the value of *λ* = 2, so that quasi-full pleiotropic reduction can be obtained with deviation of *α* of order 1 (*ϕ*_*λ*=2_(*α* = −1.5) *<* 0.05). We choose the initial functions 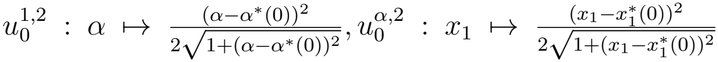 according to earlier assumptions of local convexity (Eq. (H)). We also set the value of the initial displacement of the optimum *θ*_1_ at 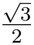, which represents a significant initial change in optimum, as it leads to a substantial initial decrease of population size with 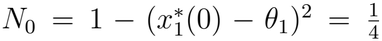. In our simulations, we explore a range of ratios of selection strengths *g* ∈ {0.05, 0.1, 0.5, 1, 5, 10} and mean epistatic coefficients *ē* ∈ {−1, −0.5, −0.1, 0, 0.1, 0.5, 1} . We address the robustness of our conclusions to different values of initial displacement of *θ*_1_ and of *λ* in Appendix E.5 and E.6, respectively.

#### Transient trajectories

We numerically solve the limit system (10) for each set of parameters until it reaches a stationary state (see Fig. 2). In each panel, corresponding to a given pair of parameter values, we display the transient trajectories in the phase space 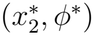 with different colors corresponding to trajectories from different initial conditions.

**Figure 2:**
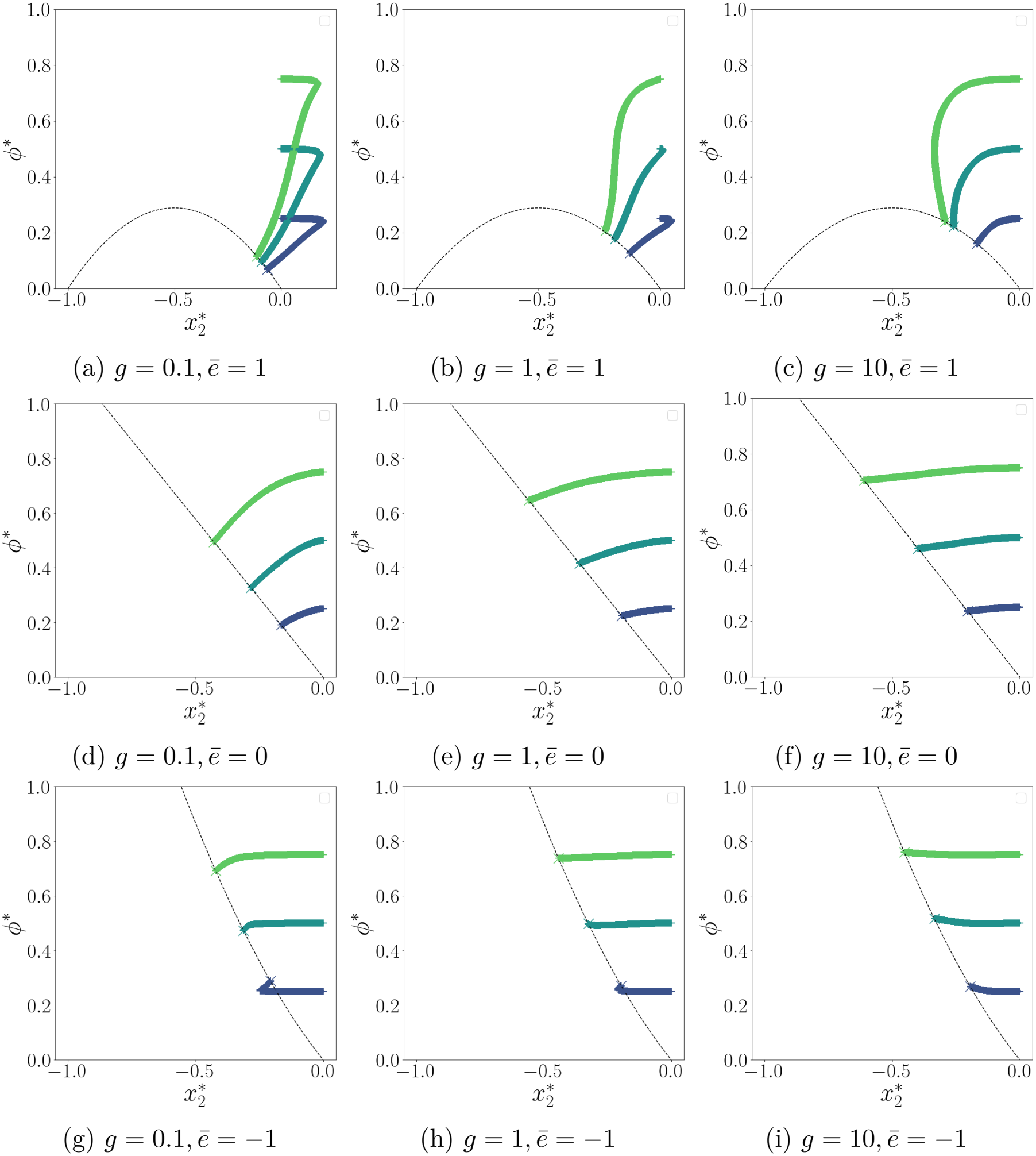
Transient trajectories in the phase space (*x*_2_, *ϕ*) given by numerical solutions of the limit model (10). Left to right: increasing selection ratio *g* (stabilizing versus directional selection). Bottom to top: negative to positive mean epistatic coefficient (*ē*). The colored lines represent three adaptive trajectories corresponding to three different initial values for the modifier of pleiotropy {0.25, 0.5, 0.75}. The black dotted line in each panel depicts the limit manifold of stationary states as described by (53), (54), (55) and (56). Note that *ē* influences the manifold, whereas *g* does not.

We also plot in black the projection of the limit manifold described in (53), (54), (55) and (56) onto the phase space. These trajectories display a diversity of dynamics that is nonetheless largely qualitatively (but not quantitatively) homogeneous for a given mean epistatic coefficient (by row).

For the strongly positive mean epistatic coefficient *ē* = 1 (Fig. 2, upper row), all trajectories show a severe reduction of pleiotropy. This is consistent with our observation above that, for large *ē* and significant initial displacement of the optimum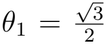, the modifier of pleiotropy *ϕ*^*\**^ is asymptotically uniformly bounded by approximately 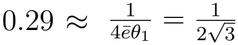. When combined with a small selection ratio *g* (strong directional selection on 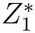 relative to stabilizing selection on 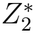), all three trajectories initially see an increase in 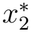 (see Fig. 2a), in agreement with the analytical result regarding the initial adaptive change. This might seem paradoxical, since initially increasing 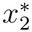 directly leads to an additional displacement of 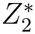 from its optimum. However, in a context where the initial benefit of adapting 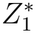 towards *θ*_1_ is far greater than the initial cost of maladaptation of 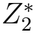, increasing 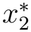boosts the former through (positive) epistasis with 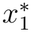.

When there is no epistasis (*ē* = 0, middle row), all trajectories are monotonic, showing a decrease both in *ϕ*^*\**^ and 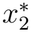. However, the trajectories indicate that *most* of the adaptive change occurs in 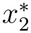 rather than in *ϕ*^*\**^, and that this is more pronounced with increasing *g* (left to right). When the stabilizing selection on trait 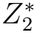 is an order of magnitude greater than the directional selection on 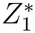 (*g* = 10), there is very little change observed in the modifier of pleiotropy (Fig. 2f).

Finally, when the mean epistatic coefficient is negative (lower row), *ϕ*^*\**^ does not evolve significantly across selection ratios, with most of the adaptive response coming from 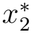. Note that for small initial values for *ϕ*^*\**^ (purple lines), pleiotropy *ϕ*^*\**^ even *increases* along the trajectories for all three selection ratios. When *g* = 10 (Fig. 2i), the increase of pleiotropy occurs across all trajectories.

These findings can be understood in terms of the relative timing in the adaptation of the two traits (see Fig. 3). When *g* is small (Fig. 3c and Fig. 3a), adaptation of 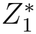 and 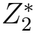 proceeds in two successive phases: a first phase of adaptation of 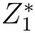 under directional selection and a second phase of adaptation of 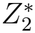 under stabilizing selection. The first phase fades as 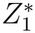 gets sufficiently close to *θ*_1_, and the second phase begins where the distance between 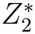 and *θ*_2_ starts decreasing. When *g* is large (Fig. 3d and Fig. 3b), conversely, adaptation in the two traits occurs simultaneously. This is because weak stabilizing selection allows large deviations in 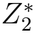 to be tolerated until 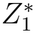is close to its optimum, whereas strong stabilizing selection does not.

**Figure 3:**
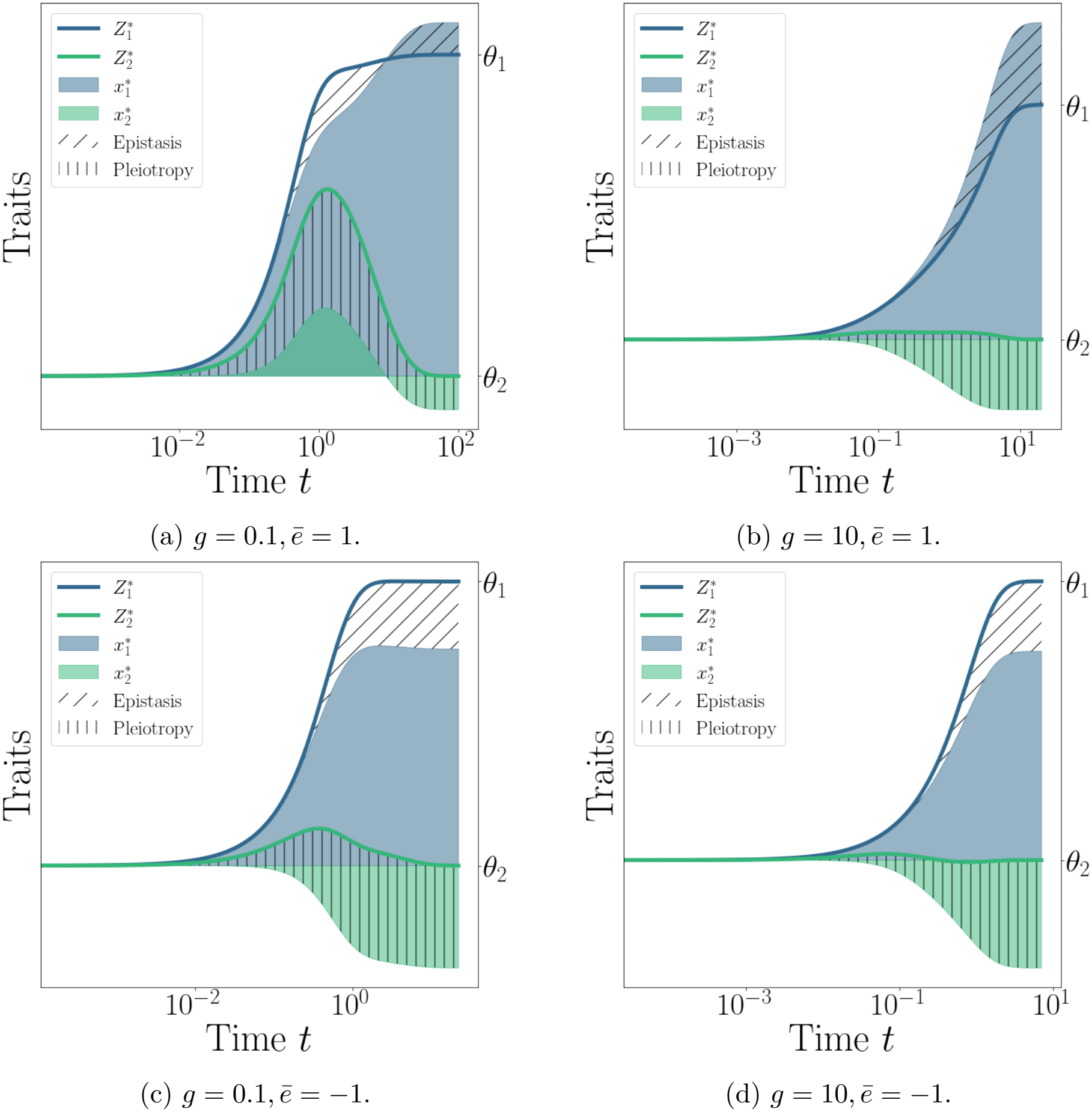
Transient trajectories of the two traits 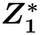 and 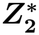. given by numerical solutions of the limit model (10) (with optima 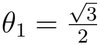 and 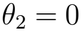). Colored lines represent changing trait values, and filled regions represent the contributions of the genetic components and factors to those trait values. Recalling that 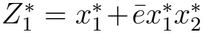 and 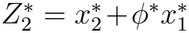, “epistasis” refers to the effect of the interaction between 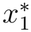 and 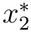 on 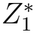, and “pleiotropy” refers to the effect of *ϕ*^*\**^ and 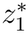 on 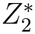. The panels shown here correspond to the corner panels of Fig. 2, with extreme values of *g* and *ē*. For each panel, initial pleiotropy is set to an intermediate value (*ϕ*^*\**^(*t* = 0) = 0.5). Note the logarithmic scale for the time axis.

Taking the first case of small *g*, when *ē* is negative (Fig. 3c), selection on 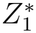 drives the change in 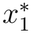 as well as in 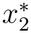 (via epistasis) during the first phase of adaptation. *ϕ*^*\**^ changes little because its deleterious effect on 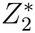 matters less for individual fitness. When 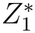is sufficiently adapted, a second phase of adaptation in 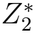 begins. If the initial value of 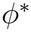 is small enough, the earlier negative change in 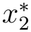can leave 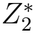 negative, and 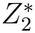is driven to increase toward its optimum through increasing 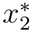 and pleiotropy (*ϕ*^*\**^) (Fig. 2g, purple line). If the initial value of *ϕ*^*\**^ is large enough, however, 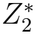 will be positive, and 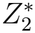 is driven to decrease toward its optimum by both decreasing 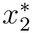and *ϕ*^*\**^ (Fig. 2g, green lines). When *ē* is positive (Fig. 3a), the dynamics are simpler to explain. The first phase of directional selection drives *x*_1_ and *x*_2_ to strongly increase, leaving 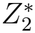 strongly positive and to be reduced in the second phase by decreasing 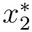 and *ϕ*^*\**^ (Fig. 2a).

When *g* is large, strong stabilizing selection prevents 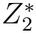 from straying far from its optimum while 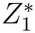 is adapting. With negative *ē* (Fig. 3d), 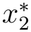 decreases to contribute to adaptation in 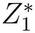, and *ϕ*^*\**^ is maintained or increased to keep 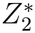 close to zero (Fig. 2i). With positive *ē* (Fig. 3b), 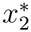 is under conflicting demands: a weak upward pull from 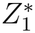, and a strong downward pull from 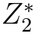 that is greatest when initial pleiotropy is high. As 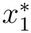 increases beyond a threshold, pleiotropy decreases to allow 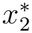 to escape these conflicting pressures (Fig. 2c).

When *g* is neither small nor large, we see dynamics that are intermediate between the above two sets of dynamics for small *g* and for large *g*.

#### Stationary states

In Fig. 4, we summarize the relative contribution of *ϕ*^*\**^ versus 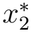 to ultimately resolving the adaptive conflict. We do so for the full range of parameters (*g, ē*) chosen for the simulations. Fig. 4 shows a gradient of combinations of the two compensatory mechanisms, where different mechanisms dominate in different regions of the parameter space. Overall, there is more change in the pleiotropy modifier as epistasis goes positive (bottom to top) and as directional selection is stronger relative to stabilizing selection (right to left). Conversely, there is more polygenic compensation as epistasis goes negative and as stabilizing selection is stronger relative to directional selection. Importantly, the influence of *g* on the balance between pleiotropy reduction and polygenic compensation is not captured unless variances in 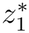 and *ϕ*^*\**^ are allowed to evolve according to (10). When the system is modeled with fixed variances in 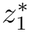 and *ϕ*^*\**^, the dependence on *g* disappears (see Fig. 12). Fig. 4 also shows that most of the evolutionary change at the modifier consists in a reduction of pleiotropy, except in the bottom right corner. With strongly negative epistasis and high *g*, there is an increase of pleiotropy.

**Figure 4:**
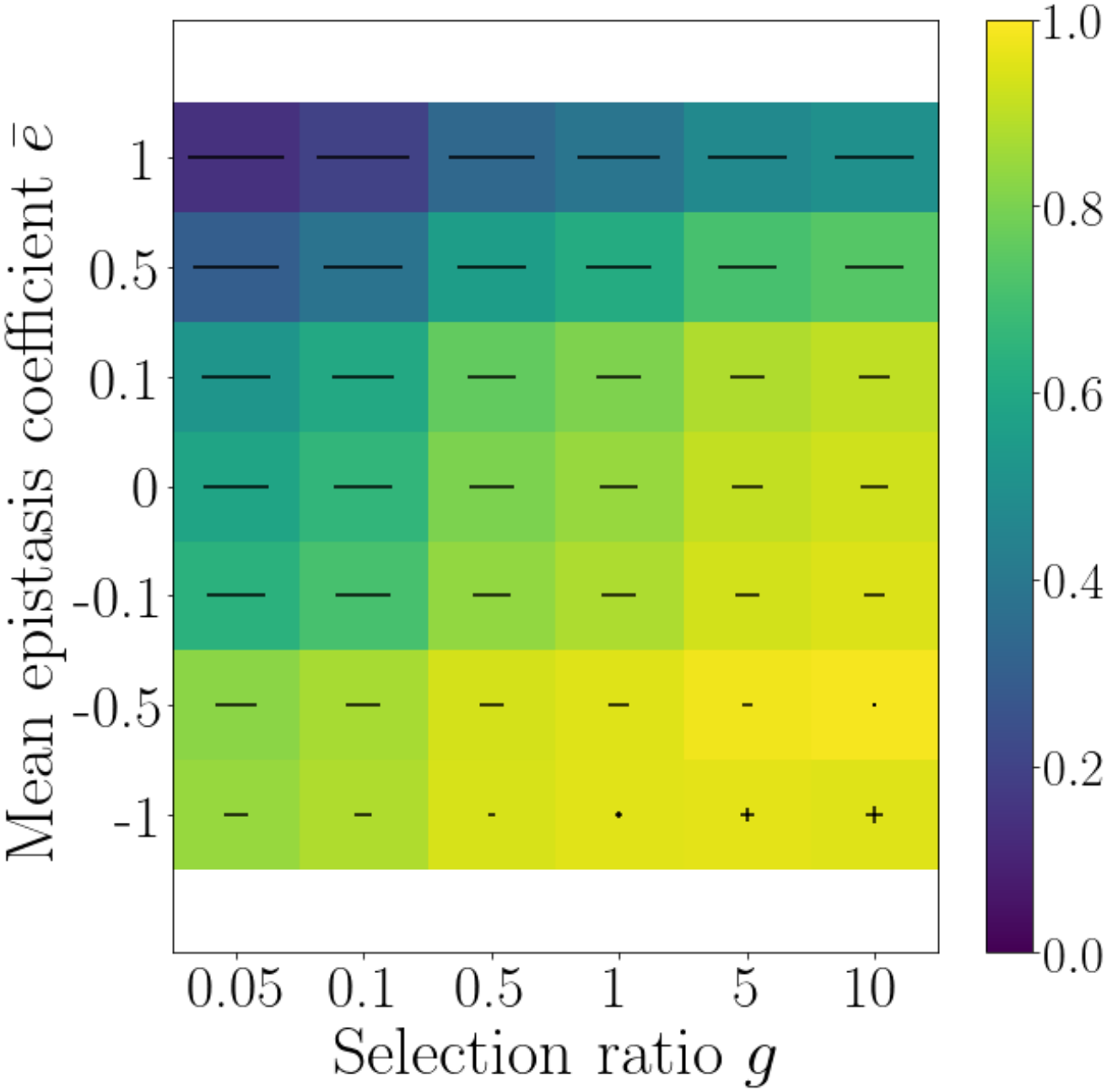
Polygenic compensation (light) vs. evolution of pleiotropy (dark) as a function of the ratio of selection strengths *g* (x-axis) and mean epistatic coefficient *ē* (y-axis). The color represents the proportion of adaptive change from initial to final states that is due to polygenic compensation versus evolution at the pleiotropy modifier locus. The sign in each square indicates whether the pleiotropic link has decreased (-) or increased (+), and the size of the sign indicates the magnitude of the change in pleiotropy.

## 4 Discussion

How do evolving populations adapt to novel selection pressures without undermining the adaptations they already possess? This problem becomes acute with the recognition of pervasive pleiotropy across the genome (Stearns 2010; Paaby and Rockman 2013; Zhang 2023; Mackay and Anholt 2024). To address this, we presented a model of adaptation under conflicting directional and stabilizing selection on two pleiotropically linked traits, formalized as a quantitative-genetic system combining a major-effect pleiotropic locus (with continuous alleles *x*_1_), a modifier of pleiotropy (with continuous alleles *α*), and a polygenic background (*x*_2_). The model decomposes the response to selection into pleiotropy reduction versus polygenic compensation, and shows how their relative contribution forms a gradient of combinations that depends on the ratio of stabilizing to directional selection strengths (*g*) and the mean epistasis coefficient (*ē*) (Fig. 4). Pleiotropy reduction contributes more in the two-phase mode of adaptation, where stabilizing selection is weak enough to tolerate the deleterious pleiotropic effects from directional adaptation that are only later tuned down. This is in agreement with a previous proposal of pleiotropy reduction as a mechanism of resolving pleiotropic conflict that pictures this mechanism as operating in a secondary phase to the initial adaptation (Pavlicev and Wagner 2012). However, we also find that our proposed mechanism of polygenic compensation contributes more in the simultaneous mode of adaptation where stabilizing selection forces deleterious pleiotropic effects to be compensated during directional adaptation. We also find that the sign and magnitude of epistasis introduces non-monotonic and counterintuitive dynamics, including parameter regions where pleiotropy increases. When epistasis is negative, the adaptive conflict due to pleiotropy becomes an adaptive advantage.

A methodological contribution of this work is to extend previous analytical frameworks (Dekens, Otto, and Calvez 2022 and Dekens and Mirrahimi 2022, and references therein) to explicitly model and analyze the joint inheritance of several continuum-of-alleles Mendelian loci alongside an infinitesimal polygenic background within a single population dynamic model with non-linear genotype–phenotype interactions. This integrated approach provides a framework for modeling the dynamics of “omnigenic” genetic architectures (Boyle, Li, and Pritchard 2017; Wray et al. 2018; Liu, Li, and Pritchard 2019), in which a trait (*Z*_2_ in our study) is influenced by a small number of large-effect loci together with a very large number of small-effect loci. Evidence from GWAS and QTL mapping increasingly supports this picture for many traits (Bomblies and Peichel 2022), yet the large-effect loci and polygenic components have traditionally been modeled independently, respectively in population genetic and quantitative genetic approaches.

A further methodological contribution is to indicate how the evolutionary dynamics of the model, governed by a complex integro-differential equation, converge to a low-dimensional limit system in a regime of small mutational variance (building on Diekmann et al. 2005; Perthame and Barles 2008; Barles, Mirrahimi, and Perthame 2009; Mirrahimi and Roquejoffre 2016; Calvez, Garnier, and Patout 2019; Patout 2023; Dekens, Otto, and Calvez 2022; Dekens and Mirrahimi 2022; Garnier et al. 2023). While the fully rigorous mathematical treatment of this convergence is left for future work, the reduced system permits analytical results and rapid numerical solutions. It also allows the model to dispense with the common *ad hoc* assumption that the distribution of alleles at large-effect loci is Gaussian, with constant variances. This assumption is ordinarily made because following the full allelic distribution as it is reshaped by mutation and selection is otherwise intractable. In the regime of small mutational variance, however, where the allelic distributions concentrate, their rescaled log transforms formally converge to smoother profiles that are solutions of coupled, constrained Hamilton–Jacobi equations. The minimum of each profile defines the mean allelic value, and the curvature at each minimum sets the variances. The mutation–selection balance encoded in these equations thus allows the variances to evolve rather than being imposed as parameters. This is desirable because imposing fixed variances obscures the role of *g* in setting the balance between pleiotropy reduction and polygenic compensation (see Fig. 12), and misrepresents variances that, in most numerical solutions, change significantly over the course of adaptation. The methodological approach used in this paper is applicable outside the pleiotropic conflict scenario, being well-suited to non-additive genotype-phenotype maps and settings where one can expect multimodal allelic distributions. The latter could arise in a population evolving in a spatially structured environment with locally divergent optima, particularly when the trait undergoing local adaptation corresponds to a continuum-of-alleles locus accumulating mutations (or with asexual populations, see for example Mirrahimi 2017; Mirrahimi and Gandon 2020).

Further extensions could incorporate genetic drift, gene duplication, demographic stochasticity, and additional traits. Higher-order epistatic interactions (e.g., 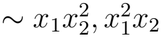) could represent nonlinear regulatory effects such as dose-response nonlinearity, saturation, and thresholds. As developed here, the model is limited to relatively simple genotype-phenotype maps in which the real-valued, one-dimensional traits *Z*_1_ and *Z*_2_ are simple functions of *x*_1_, *α, x*_2_ rather than being dynamic outputs of gene regulatory networks. The genetic architecture covers the extremes of the single-locus-to-polygenic spectrum, but not the intermediate case of dozens of genes that would be expected for a gene regulatory network. We have instead allocated model complexity to the simultaneous operation of two modes of response to selection with different genetic architectures.

We conclude by drawing out implications of this study for two evolutionary processes: (1) resolution of pleiotropic conflict after co-option, and (2) adaptive developmental system drift.

### Co-option

Co-option occurs when one or more genes ancestrally expressed in one location get expressed in a new location. Co-option is recognized to be an important mechanism for the generation of morphological novelty because, unlike *de novo* genetic changes, co-option of a single gene such as a transcription factor can recruit a suite of other genes with established regulatory relationships (True and Carroll 2002; Carroll 2008; DiFrisco, Wagner, and Love 2023). If the novel trait is under directional selection while the ancestral trait is already adapted and under stabilizing selection, the result is a pleiotropic conflict of the kind we have analyzed.

In the context of co-option, *x*_1_ is the co-opted gene and *Z*_1_ is the novel trait under directional selection. *x*_2_ is the polygenic background of the original trait *Z*_2_, in which *x*_1_ is also expressed and which is under stabilizing selection. The modifier (*α*) represents a molecular factor that interferes with *x*_1_’s effect in *Z*_2_: for example, a trans-acting repressor, an accessibility modifier, or cis-regulatory element of *x*_1_ bound by *Z*_2_-specific transcription factors. Immediately after co-option, the co-opted gene will have *ϕ*(*α*) ≈ 1 as an initial condition because the regulatory interactions that would gate *x*_1_’s effect in *Z*_2_ do not yet exist.

The epistasis coefficient *ē* can be understood as the coarse-grained degree to which the co-opted gene drags regulatory machinery from *x*_2_ with it into the novel context. The sign of *ē* determines whether the compensatory change in *x*_2_ aids or opposes adaptation in *Z*_1_. When *ē <* 0, the negative change in *x*_2_ that compensates for the displacement of *Z*_2_ from its optimum simultaneously adds to *x*_1_’s contribution to *Z*_1_. When *ē >* 0, the two demands on *x*_2_ are in conflict. Positive versus negative epistasis in this understanding result from whether the ancestral polygenic substrate happens to be well matched or poorly matched to the new function of *x*_1_ in *Z*_1_. Finally, when *ē* ≈ 0, *x*_1_ acts on *Z*_1_ via a pathway that is effectively decoupled from *x*_2_.

With these correspondences in place, the model yields predictions about the evolutionary aftermath of co-option. Pleiotropy reduction occurs across much of the parameter space we explored (Fig. 4): the modifier *α* tends to evolve toward values that decouple *x*_1_’s effect on the ancestral trait *Z*_2_, consistent with prevailing evo-devo expectations (e.g., Prud’homme, Gompel, and Carroll 2007; Carroll 2008). The model identifies the conditions under which this occurs: pleiotropy reduction predominates when directional selection on the novel trait is strong relative to stabilizing selection on the ancestral trait and epistasis is positive. When stabilizing selection is stronger, polygenic compensation becomes the primary mode of conflict resolution. Co-option events from developmentally entrenched ancestral contexts should therefore leave more signatures of polygenic compensation and fewer large-effect regulatory changes separating the two expression domains compared to co-option events from less selectively constrained ancestral contexts.

The sign and magnitude of regulatory entanglement (*ē*) provide a second set of predictions. Strong positive epistasis, corresponding to co-option events in which the ancestral background *x*_2_ strongly interferes with adaptation in *Z*_1_, bounds equilibrium pleiotropy *ϕ*(*α*^*\**^) from above (Section 3.1), effectively forcing low pleiotropy regardless of the relative strengths of selection. Strong negative *ē* makes polygenic compensation a more effective adaptive strategy, and in some parameter regions, can favor increased pleiotropic coupling. As |*ē*| is small, most of the adaptive change occurs in *x*_2_, increasingly so as *g* increases (see Fig. 4).

Although particular reports of co-option do not include all of the data and measurements needed to comprehensively test the above predictions, existing studies provide a starting point. For example, butterfly eyespots (*Z*_1_) are thought to have evolved by co-option of part of an ancestral regulatory network that patterns antennae, legs, and wings (*Z*_2_) (Murugesan et al. 2022). In this case, pleiotropy of a major locus Dll (*x*_1_) is retained after co-option: knockout of Dll removes the eyespot and severely damages the appendages. Disruption of a single enhancer of Dll has a similar effect, indicating that the traits have not acquired context-specific regulation of *x*_1_ (*ϕ*(*α*) ≈ 1). Eyespots also share more open chromatin with the antennae and cluster transcriptomically closer to antennae than to other sampled tissues, suggesting high |*ē*| . According to our results, if *ē* were to be strongly positive, this asymptotically constrains the pleiotropy level to be low and is thus incompatible with *ϕ*(*α*) ≈ 1 as a final state of adaptation, at least with respect to the enhancer of Dll. Finally, given that the appendages are essential for function, high *g* is a plausible assumption for this system. With the above findings and assumptions as input, the model predicts that pleiotropic conflict has been resolved principally via polygenic compensation. This prediction can be tested via transcriptomic comparison of the antennae with the antennae of butterflies that diverged before the evolution of eyespots, together with molecular tests of natural selection.

### Adaptive developmental system drift

If we compare a population that has adapted to conflicting selection pressures on *Z*_1_ and *Z*_2_ with a related population in which *Z*_1_ was not under directional selection, these populations will have evolved different genetic underpinnings for *Z*_2_ even though *Z*_2_ has not changed. This is a case of developmental system drift (DSD), the phenomenon of homologous traits evolving divergent genetic underpinnings (True and Haag 2001; McColgan and DiFrisco 2024). DSD can be driven by genetic drift, but viewed as a general pattern not tied to drift as a particular evolutionary mechanism, genetic divergence underlying a conserved trait can also be driven by adaptation in other traits that are pleiotropically linked to the conserved trait (Johnson and Porter 2006; Pavlicev and Wagner 2012; Schiffman and Ralph 2022). The model presented here is a quantitative model of this latter process of “adaptive DSD,” complementary to a recently proposed quantitative model of neutral DSD (Veller and Muralidhar 2026).

Existing work on adaptive DSD has considered adaptive response to pleiotropic conflict to lie at a modifier locus similar to *α* (Pavlicev and Wagner 2012), downstream targets of pleiotropic loci in branched regulatory pathways (Johnson and Porter 2006), or network topologies (Schiffman and Ralph 2022). By combining Mendelian and polygenic models, we can analytically decompose the genetic architecture of adaptive DSD more broadly.

Change in either *ϕ*(*α*) or *x*_2_ will constitute adaptive DSD in *Z*_2_ compared to a population with *Z*_2_ that has not undergone the same adaptive process. These changes should possess different genomic signatures: local changes in a large-effect regulatory locus for *ϕ*(*α*) versus diffuse changes in many small-effect loci spread across the genome. The model shows that the relative contribution of *ϕ*(*α*) and *x*_2_ to adaptation depends on *g* and *ē*. Thus, *g* and *ē* predict the genomic signatures of local versus diffuse DSD, and the genomic signatures can be used to infer *g* and *ē*. High *g* (strong stabilizing selection, weak directional selection) favors polygenic compensation (diffuse DSD) whereas low *g* shifts the balance toward pleiotropy reduction (local DSD), which dominates when *ē* is strongly positive. As with co-option, then, the more entrenched *Z*_2_ is, the more likely adaptive DSD is to be diffuse, whereas stronger selection on *Z*_1_ with positive epistasis predicts local DSD. Strong negative *ē* favors polygenic compensation (diffuse DSD) and can also increase pleiotropy (local DSD). Epistasis is not clearly indicated in existing reports of DSD but the model shows that its sign affects the expected genomic signature.

A general setting in which pleiotropic conflict is likely, and which may give rise to adaptive DSD, is the evolutionary divergence of serial homologues such as teeth, limbs, leaves, or segments. Serial homologues can be expected to have more shared pleiotropic genes than traits related by co-option. In this context, then, rather than treating *Z*_1_ and *Z*_2_ as different body parts, we interpret *Z*_1_ as the changing aspect of the diverging homologue and *Z*_2_ as whatever trait remains stabilized across the serial homologues, which may belong to one physical body part or several. As with co-option, a shared developmental variable (*x*_1_) is recruited for *Z*_1_, displacing a conserved trait *Z*_2_ from its optimum. Unlike with co-option, we do not assume that *ϕ*(*α*) ≈ 1 at the start because the coupling between homologues at the start of an episode of adaptive divergence can reflect a history of prior increases or decreases in pleiotropy. The two modes of adaptive resolution correspond to two contrasting views of how serial homologues diverge. Pleiotropy reduction corresponds to the more standard view that specialization occurs by severing pleiotropic linkages through modular, position-specific regulation (Averof and Patel 1997; Prud’homme, Gompel, and Carroll 2007; Carroll 2008; Wagner, Pavlicev, and Cheverud 2007). An alternative view is that disruptive changes in one serial homologue are absorbed by compensatory changes in the polygenic basis of the stabilized homologue(s), without pleiotropy reduction.

A striking example of the compensation mode in a serially homologous system is the evolution of mouse molars (Sémon et al. 2025). Mice evolved two novel cusps on the lingual side of their upper molars while lower molar morphology remained largely conserved. In contrast, hamsters retain the ancestral morphology in both upper and lower molars. The novel cusps in mouse evolved in part through increased bucco-lingual polarity in the growth field of the upper molar. The lower molar showed a slight, weaker increase in bucco-lingual polarity despite overall morphology changing little. In this system, we therefore interpret *Z*_1_ as upper molar bucco-lingual polarity, *x*_1_ as a pleiotropic component of the polarity mechanism shared across upper and lower molars, *Z*_2_ as the stabilized lower molar morphology, and *α* as a lower-molar-specific regulator of the polarity component *x*_1_ (e.g., *Nkx2-3*, see Pantalacci et al. 2017). Comparison with hamster showed that, in mouse, alongside the adaptive changes in the upper molar, the developmental and transcriptomic basis of the lower molar diverged extensively from the hamster lower molar despite both of these lower molars being highly similar (Sémon et al. 2025). This suggests that extensive compensatory genetic changes (*x*_2_) in the mouse lower molar offset the effect of the pleiotropic polarity variable (*x*_1_) that was modified to build the novel cusps. Pleiotropy reduction in this system was not detected but cannot be excluded. One way to detect whether pleiotropy reduction has occurred would be to test whether variation in the shared polarity component (*x*_1_) affects the lower molar less in mouse than in hamster, and whether a lower-molar-specific factor such as *Nkx2-3* modulates that effect. If indeed pleiotropy reduction contributed little, the model results imply that the molar system is characterized by high *g*, negative *ē*, or both. Sémon et al. 2025 also report upper-molar-specific changes, which lie outside of the model (see Hagolani et al. 2025 for a simulation model of tooth evolution that includes both shared and tooth-specific regulation). A similar evolutionary pattern of diffuse adaptive DSD was reported for bat hindlimbs compared to mouse hindlimbs, attributed to the adaptive evolution of bat wings (Sémon et al. 2025). The adaptive conflict in bats appears to have been resolved by transcriptomic changes consistent with polygenic compensation in the relatively conserved bat hindlimb, alongside wing-specific regulatory changes (Cretekos et al. 2008; Booker et al. 2016).

Pleiotropy reduction has been implicated in studies of limb evolution in which selection for functional specialization of limbs is associated with weakened phenotypic covariation across forelimbs and hindlimbs (Young and Hallgrímsson 2005; Young, Wagner, and Hallgrímsson 2010). A complication is that while reduced covariation can result from pleiotropy reduction, it can also result from organ-specific genetic changes without pleiotropy reduction, or from combinations of the two. Another candidate case of pleiotropy reduction between serial homologues is the cichlid feeding apparatus, where a pleiotropic locus affects the shape of the oral and pharyngeal jaws and the candidate gene *smad7* (*x*_1_) at that locus shows correlated expression between the jaws. This correlation was absent in a species that specializes in algae-scraping and has weakly covarying jaws (Conith and Albertson 2021). Such cases do not exclude the possibility that polygenic compensation has also occurred. In fact, the model suggests that pleiotropy reduction and polygenic compensation will often be combined, and care must be taken not to attribute the resolution of adaptive conflict to a single mechanism when the evidence does not rule out the alternative.

Despite the expected prevalence of the combined mode of adaptive response, we suggest that pleiotropy reduction, and thus local DSD, is inherently more likely to be detected than polygenic compensation for the same reason that small numbers of large-effect alleles are more likely to be detected than large numbers of small-effect alleles (Rockman 2012; Bomblies and Peichel 2022). In this light, it is worth reconsidering the longstanding observation that genomic signatures of selection often cannot be matched to any obviously adapting trait (Sella et al. 2009; Pritchard and Di Rienzo 2010; Pavlicev and Wagner 2012; Boyle, Li, and Pritchard 2017). Some of this may reflect polygenic compensation, in which many genes change so that the trait they control can stay the same.

## Acknowledgements

We thank Günter Wagner, Mihaela Pavličev, Sophie Pantalacci, and Marie Sémon for helpful comments. L.D. would like to thank Hélène Hivert for helpful conversations about numerical methods involved in this work. This work was supported by the Francis Crick Institute, which receives its core funding from Cancer Research UK (CC2240), the UK Medical Research Council (CC2240), and the Wellcome Trust (CC2240).

## Data Availability Statement

This article does not present new data. Code to run the numerical simulations is available at (*GitHub link to be added*).

